# Evaluating the Influence of Attention on Neural State Boundaries during Narratives

**DOI:** 10.64898/2026.12.14.773852

**Authors:** Djamari Oetringer, Dora Gözükara, Aya Ben-Yakov, Karen L. Campbell, Linda Geerligs

## Abstract

Our senses continuously receive a stream of complex and dynamic information. The brain organizes this information into meaningful events, allowing us to efficiently extract relevant information, remember it, and act upon it. These events have been related to ‘neural states’: segments of time in a particular brain region with stable patterns of brain activity, which tend to coincide with events in the stimulus. Previous literature has argued that attention plays a role in driving the segmentation of events as well as neural states. In this study, we specifically investigated the hypothesis that moments relevant for the task at hand would coincide with a neural state boundary, while that same moment would not coincide with a boundary if it was irrelevant. In other words: attending a particular stimulus feature would improve alignment between neural states and that feature. To investigate this, fMRI was measured for 55 participants while they listened to 3 audiobook stories. In all 3 stories, 2 narrators were taking turns, and the audio was dominantly presented in the right ear at some moments, and in the left ear at others. To control attention, participants performed one attention task per story: attend the narrator, attend the sound location, or ignore all narrator and sound location changes. In all cases, participants were also following the story. Contrary to our hypothesis, we found evidence for the absence of an attention effect: attending a particular low-level stimulus feature did not improve alignment between that feature and neural states throughout the brain, further supported by a post hoc Bayesian analysis. These results challenge the assumption that attention straightforwardly enhances feature-specific segmentation and suggest a more nuanced relationship between attentional focus and event representation.

## Introduction

In our daily lives, we are continuously exposed to an overwhelming stream of sensory information. Despite its complexity, we can efficiently process and extract meaning from this input, which is partially enabled by the cognitive mechanism of event segmentation. Event segmentation refers to the automatic parsing of continuous experiences into discrete events, which facilitates both information processing and memory formation (Kurby and Zacks, 2008; Zacks et al., 2007). At the neural level, event segmentation has been linked to transitions between stable patterns of brain activity, known as neural states (Geerligs et al., 2021), though also referred to as “events in the brain” and “neural events”. These transitions, or neural state boundaries, often align with event boundaries in the stimulus (Baldassano et al., 2017; Geerligs et al., 2022; Oetringer et al., 2025a; Sava-Segal et al., 2023; Williams et al., 2022). Here, an event boundary refers to a new unit of information having started in the stimulus, often determined by having participants press a button whenever they think new a unit has started, and aggregating the responses of all participants together (e.g., Ben-Yakov and Henson, 2018; Zacks et al., 2001a). Neural state boundaries have specifically also been shown to align to changes in stimulus features that are relevant to a particular brain area (Oetringer et al., 2025a).

From the literature discussed above, it is clear that event segmentation and neural states are shaped by stimulus properties. In this study we are particularly interested in understanding the role of attention in shaping event segmentation in addition to the role of the stimulus. Attention is known to modulate perception, memory, and neural processing by selectively enhancing relevant information while suppressing irrelevant details (Noyce et al., 2022; Yantis, 2008). More specifically, attention to a particular stimulus has been associated with increased brain activity in response to that stimulus (Petkov et al., 2004; Woodruff et al., 1996; Woods et al., 1992). Such neural correlates have particularly been shown in highly controlled experiments, but differences in attention have been shown to affect neural activity in naturalistic environments as well. For example, attention to similar aspects of the stimulus leads to increased similarity of neural responses across participants (Ki et al., 2016; Lahnakoski et al., 2014; Nastase et al., 2017). Furthermore, attention appears to be required for information to propagate beyond early sensory regions to higher level areas (Regev et al., 2019).

Various studies have specifically explored the relationship between attention and event segmentation. Both Bailey et al. (2017) and De Soares et al. (2024) had participants perform an event segmentation paradigm using button presses, but under different attention conditions. They showed that participants segmented the stimulus differently depending on the attention condition. However, instructing participants to attend differently could, consciously or subconsciously, directly affect how participants decide to press the button, regardless of how they (subconsciously) perform event segmentation. Nonetheless, attention has been shown to affect event segmentation in other, more indirect, measures as well. The dwelling paradigm (Hard et al., 2011) is one such measure, where participants look at a visual stimulus frame-by-frame, pressing a button at their own pace to continue to the next frame. A slowdown in button presses is considered as moments with high attentional processing, and these moments appear around event boundaries (Kosie and Baldwin, 2019a,b). Additionally, objects appearing around event boundaries tend to be remembered better than those presented in the middle of an event, possibly due to an increase of attentional processing (Pradhan and Kumar, 2022; Swallow et al., 2009), also accompanied by a hippocampal response at retrieval (Swallow et al., 2011). Leveraging the common finding that the presence of event boundaries affects memory (Clewett et al., 2019), it has also been shown that a change in task elicits an event boundary (Wang and Egner, 2022), and that more attention to event boundaries impairs across-event memory (Heusser et al., 2018). Taken together, it is clear that event boundaries are associated with attention. It is however less clear how attention can drive which moments are perceived as event boundaries.

Here, we investigate this question in an implicit way by altering participants’ attentional state and studying how this affects the timing of neural state boundaries. There has been one previous study that aimed to address a similar question but with a different focus. Specifically, De Soares et al. (2024) had given their participants an attention task by giving them four questions about the content of the auditory story to attend to. Each question related to one out of four stages in an event script. For example, a story taking place at a restaurant would consist of the stages ‘entering’, ‘being seated’, ‘ordering’, and ‘food arriving’, with one question relating to each stage (e.g., “what does each person order?”). Thus, participants would attend one question at a time and, when a new stage started, they switched to the next question. The authors showed that starting to attend the next question (or, a change in task) could elicit a neural state boundary in specifically the medial prefrontal cortex (mPFC). Here, we instead give participants one question to attend throughout the whole story, with some moments relevant to some participants but not to others. Thus, we investigated whether relevant moments to the task at hand elicits neural state boundaries, avoiding event boundaries (and possible neural states) due to a change in task (Wang and Egner, 2022).

More specifically, we investigated whether attending a particular stimulus feature leads to a better alignment of neural state boundaries with that particular feature. To this end, we used functional magnetic resonance imaging (fMRI) and had participants listen to the same audiobook stories, but with an attention task designed such that particular moments in the stimulus were relevant to some participants but not to others. We particularly hypothesized that low-level sensory areas (such as primary auditory cortex) may not be affected by attention, while high-level areas (such as the medial prefrontal cortex) would show a better alignment between their neural states and the relevant stimulus feature. The high-level and low-level distinction in the hypothesis is based on a previous studies showing that unattended streams of information are still processed in early sensory regions (Golumbic et al., 2013; Regev et al., 2019). Through this setup, we hope to advance our understanding of how selective attention shapes the segmentation of information at the neural level.

## Methods

### Participants

Data were collected from 63 participants. All participants were native speakers of Dutch, were fMRI-compatible, had normal hearing (including no tinnitus), had normal or corrected-to-normal vision, had no psychiatric diagnoses (including ADHD), and had not participated in the pilot studies related to this study. From this full sample, some participants and runs needed to be excluded due to technical difficulties or noisy data (see Supplementary Section A for the reasons for further exclusions and a full overview of the available data). This resulted in a final set of 55 participants (aged 18 to 36 years, 40 female, 15 male). Data collection was approved by the local ethical review board (NL45659.091.14, METC Oost-Nederland, CMO code 2014/288). All participants gave their informed consent and received a monetary compensation of 15 euros per hour.

### Experimental design

We designed the experiment in such a way that participants experience the exact same stimulus, while some aspect of that stimulus was relevant for some but not for others.

#### Stimulus

Participants listened to 3 Dutch stories that were taken from an audiobook (“Joyride & andere spannende verhalen” by René Appel) and ranged from 11 to 15 minutes, but were cut down to about 10 minutes each. Each of these stories was edited to introduce changes that participants could attend to. To keep our design close to potential real-world situations, we introduced changes in *narrator* and *sound location*. As part of the narrator adjustments, two different narrators could be heard throughout each story, and they were taking turns. This was implemented by taking the original audio file from the audiobook, and shifting the pitch of the original voice using the Pitch Shifter tool in *Premiere Pro* with a Transpose Ratio of 1.11 to create a narrator with a high-pitched voice, and a Transpose Ratio of 0.90 to create a narrator with a low-pitched voice. We expect this adjustment to be meaningful in the context of event segmentation, as a change in speaker identity has previously been shown to induce event boundaries measured by a spoken word sequence memory paradigm (Raccah et al., 2023). Samples of the stimulus, including examples of changes in narrator, are shared together with the data (see Data and code availability). As part of the sound location adjustments, the audio was either dominantly presented to the left ear or dominantly presented to the right ear. This was done by loading the audio file into Python using *librosa*, making it mono rather than stereo, and, for each timepoint, multiplying the value in the non-dominant ear by 0.4. Just like the two narrators taking turns, the sound was presented left-dominant during certain parts of the story, and right-dominant during others, with many switches between them throughout each story, none of which coincided with a change in narrator. A fixation cross was presented on the screen, but without explicit instructions to actually fixate on the cross, to prevent participants from having an additional non-naturalistic task. Instead, the fixation cross was meant for participants to have something to fixate their eyes on while listening, if they wanted to. Participants were also allowed to close their eyes during the stories, as long as this did not make them tired.

The timings of changes in narrator and changes in sound location were based on the results of a separate behavioural event segmentation experiment. In this experiment, an independent group of participants (N = 33, 21 female, 12 male, aged 19 to 59 years old, with an average age of 25.8 years) were presented with the audiobook stories that were already cut down to about 10 minutes, but did not yet include the adjustments in narrator and sound location. After explaining the concept of event segmentation, they were instructed to press a button whenever they thought a new unit had started. Half of the participants were instructed to make the units as big as possible while still being meaningful, giving us coarse-grained event segmentation, and the other half was instructed to make them as small as possible while still being meaningful, giving us fine-grained event segmentation, similar to Zacks et al. (2001b). Button presses were combined across participants within a group by first shifting all presses to the start of a phrase, and then defining those moments as a boundary if the number of participants pressing the button exceeded a certain threshold. Similar to Ben-Yakov and Henson (2018), this threshold was determined per story per condition by first averaging the total number of button presses across participants, and setting the threshold such that the number of boundaries was closest to these averages, giving a threshold of 8 participants for each story in the fine-grained condition, and 4 or 5 participants in the course-grained condition depending on the story. Thus, this behavioural experiment gave us course-grained and fine-grained event boundaries, where the fine-grained event boundaries could be considered possible moments of interest. Changes in narrator and changes in sound location were then implemented at fine-grained event boundaries, but only if the boundary did not coincide with a coarse-grained event boundary. Additionally, per 4 moments with a change, two were randomly assigned to be a change in narrator and the other two to be a change in sound location, making the next change somewhat unpredictable. In total, there were 17 to 21 changes in narrator per story, and 16 to 22 changes in sound location per story. For a visualization of all timings including coarse-grained event boundaries, see Supplementary Section B. The coarse-grained event boundaries were used as an additional stimulus feature in our analyses pipeline (in addition to changes in narrator and changes in sound location), further referred to as just ‘event boundaries’ from here on out.

#### Attention task

To study the effect of attention, participants were given a different attention task per story. For one story, participants had to attend the changes in narrator. For another story, they had to attend the changes in sound location. For the remaining story, participants were instructed to ignore all of the changes in narrator and sound location (the “neutral” condition). Regardless of the attention task, all participants were additionally instructed to follow the story as well. Incentive to follow the story was further given by presenting open memory questions after each story, which are further described in Supplementary Section C.

More specifically, the attention task consisted of keeping track of how long the two options of the relevant adjustment in the stimulus were presented. When participants were instructed to “attend the narrator”, they had to report afterwards which of the two narrators they thought spoke more throughout the story (the one with the high-pitched voice or the one with the low-pitched voice). When attending the sound location, they had to report whether the story was presented longer on the left side or the right side throughout the story. To prevent participants from guessing or ignoring the changes when they already are certain about what they were going to answer, they additionally had to report the ratio (e.g., 75% was spoken by the high-pitch narrator, thus by extension 25% by the low-pitch narrator), meaning that they had to mentally keep track of their estimates throughout the whole story. They could respond with any number between 50 and 100, with steps of 1. For all stories and conditions, the answer was between 65 and 67%. These numbers were chosen, based on behavioural pilots, to maintain task difficulty and require attention focus on the particular stimulus feature while also making the task doable. All responses were given using button presses. For the neutral condition, participants were not given these questions afterwards. participants were instructed before the start of the next story which attention task they should perform. As a reminder, the condition was additionally presented on the bottom of the screen throughout the story.

The order of the stories was always the same, while the order of the attention conditions were counterbalanced between participants. Per story, this resulted in three groups of participants who all listened to the exact same stimulus, but one group attended the changes in narrator, one group attended the changes in sound location, and another group were not attending any of these changes, while all groups were still following the story as well.

The attention task has been behaviourally piloted in an online study with an independent group of participants (N=90 before exclusion, 50 male, 40 female, mean age 30.3). There, each participant was presented with one story and one attention condition. Then, they answered the which-was-more questions for both narrator and sound location, regardless of which they were instructed to attend. This is different from the current fMRI study, where only the question of the relevant attention task was presented after a story. With this alternative setup in the online study, we could see if the performance on the relevant attention question was higher than for the irrelevant attention question, which would indicate that the attention task is at the right level of difficulty, and that participants generally are able to perform the task. This was indeed the case, as a within-subject one-tailed t-test revealed that participants in the narrator condition performed better on the narrator question than the sound location question (Figure S3, *p* = 0.028) and participants in the sound location condition also performed better on the sound location question (*p* = 0.001). More details of this analysis can be found in Supplementary Section D.

#### Procedure

To properly prepare for the scanning session, participants first practised the attention task outside of the scanner using a separate short story as the stimulus, which was taken from the same audiobook and edited down to about 2 minutes. They practised both the narrator condition and the sound location condition.

After training, participants were put in the scanner, and an anatomical scan was performed. Then a set of technical tests were used to ensure that the sound setup was correct, before starting the first main story. Before each story, a sentence was presented on the screen that was the context of the story to set the scene. Participants would press the button at their own pace to then start the story. After each story, questions regarding the attention condition were presented right away (if not in the neutral condition), followed by open-ended memory questions (regardless of attention condition). The duration of these questions depended on the pace of the participant, but was usually 8 to 10 minutes per story.

Then, to be able to perform hyperalignment (Guntupalli et al., 2016; Haxby et al., 2020) on an independent set of data with a dynamic stimulus, participants watched an audio-visual movie stimulus. The stimulus was an episode of a Dutch TV series (“Baantjer”) that was originally about 45 minutes long, but here edited down to about 10 minutes while keeping the general narrative intact. Participants were free to move their eyes and were instructed to watch the episode as they would in their own living room.

Finally, participants completed a functional localizer task described in Supplementary Section E, of which the results are not further used in this study.

Because of the long duration of this procedure as a whole, participants were taken out of the scanner for a break after the second story and corresponding memory questions to prevent fatigue towards the end and to increase the comfort levels of the participant. Taking everything together, a full session including training and a break would typically last for about 3 hours, of which 2 hours were spent in the scanner.

#### MRI data acquisition

Data was acquired on a 3T MAGNETOM Skyra MR scanner (Siemens AG, Healthcare Sector, Erlangen, Germany) using a product 32-channel head coil. The functional scans used a T2*-weighted echo planar imaging pulse sequence with TR/TE=1500/39ms, 75° flip angle, 66 interleaved slices, 208 mm x 208 mm × 136 mm FOV, 2mm isotropic resolution, and a multiband acceleration factor of 4. Additionally, a T1-weighted scan was acquired for each participant in the sagittal orientation using a 3D MPRAGE sequence with the following parameters: TR/TI/TE = 2300/1100/3 ms, 8° flip angle, 192 slices, FOV 192 mm × 256 mm × 256 mm and a 1 mm isotropic resolution. Parallel imaging (iPAT = 2) was used to accelerate the acquisition resulting in an acquisition time of 5 minutes and 21 seconds.

Participants wore in-ear foam eartips, through which auditory stimulation could be provided in each ear independently, while also providing ear protection against the scanner noise. All stimuli were presented to the participant using *Psychopy v2021*.*2*.*3*. Before starting the first story, technical tests were used to determine whether the participant could properly understand spoken sentences and hear the differences in narrator and sound location. Volume settings were adjusted if necessary. To record the answers to open-ended memory questions, participants were additionally equipped with an optical microphone with a build-in adaptive noise-cancelling mechanism to limit the noise coming from the scanner in the audio recordings. Finally, participants were provided with a hand-held button pad with four buttons.

### Preprocessing

The preprocessing pipeline is the same as when the data was used by Gözükara et al. (2026b), where these data were referred to as the *Narrattention* dataset. All 5 BOLD runs (3 stories, a movie, and the functional localizer) and the T1-weighted anatomical image were preprocessed using *fMRIPrep* 23.0.2 (Esteban et al., 2019, 2018b), which is based on *Nipype* 1.8.6 (Esteban et al., 2018a; Gorgolewski et al., 2011). The T1-weighted (T1w) image was corrected for intensity non-uniformity (INU) with N4BiasFieldCorrection (Tustison et al., 2010), distributed with *ANTs* 2.3.3 (Avants et al., 2008), and used as T1w-reference throughout the workflow. Volume-based spatial normalization to one standard space (MNI152NLin2009cAsym) was performed through nonlinear registration with antsRegistration, using brain-extracted versions of both T1w reference and the T1w template.

For the BOLD runs, first a reference volume and its skull-stripped version were generated by aligning and averaging 1 single-band references (SBRefs). Head-motion parameters with respect to the BOLD reference (transformation matrices, and six corresponding rotation and translation parameters) are estimated before any spatiotemporal filtering using mcflirt (*FSL* 6.0.5.1, Jenkinson et al., 2002). BOLD runs were slice-time corrected to 0.696s (0.5 of slice acquisition range 0s-1.39s) using *3dTshift* from *AFNI* (Cox and Hyde, 1997). The BOLD time-series were resampled onto their original, native space by applying the transforms to correct for head-motion. The BOLD reference was then co-registered to the T1w reference using *bbregister* (FreeSurfer) which implements boundary-based registration (Greve and Fischl, 2009). Co-registration was configured with six degrees of freedom. First, a reference volume and its skull-stripped version were generated using a custom methodology of fMRIPrep. The BOLD time-series were resampled into standard space, generating preprocessed BOLD runs in *MNI152NLin2009cAsym* space. Additionally, ICA components were computed and labelled as motion-noise or not using ICA-AROMA (Pruim et al., 2015).

The remaining preprocessing pipeline was implemented in *Python*. First, motion artefacts were removed from all BOLD runs by a non-aggressive correction (Pruim et al., 2015) using the ICA components and corresponding ICA-AROMA labels, together with the WM and CSF nuisance regressors. This was followed by gray matter masking. Gray matter was defined as voxels that were measured for each participant and run, and had a value of at least 0.35 in the gray matter probability map (TPM) as provided by the SPM software. Here, a voxel was labelled as “measured” during one run when its value during the first timepoint of that run was higher than 0.8 times the mean of all voxels at that same timepoint. Then, all BOLD runs were high-pass filtered using a discrete cosine transform with a cut-off of 200 seconds. Subsequently the data was z-scored to give a mean voxel activity of zero and a standard deviation of one, and then clipped at the value of 5 to remove any remaining spikes related to head motion. Finally, the data was hyperaligned by computing the parameters using the movie run, and applying these parameters to all remaining runs. Hyperalignment functionally aligns the participants’ data to each other, improving inter-subject correlation. Specifically, we used searchlight-hyperalignment using the implementation of the PyMVPA toolbox (Guntupalli et al., 2016; Haxby et al., 2020) in which each searchlight had a radius of 3 voxels and all voxels within the gray matter mask were used as the center of a searchlight.

### Data-driven detection of neural state boundaries

To extract neural states from fMRI data, we averaged the data across participants per attention group per story, increasing the signal to noise ratio. This averaging step was preceded and followed by z-scoring of the data, to ensure equal contribution of each participant to the average across participants and equal contribution of each voxel to each brain region in the detection of neural state boundaries. The averaging process resulted in nine averaged fMRI datasets (three conditions and three stories) from which we could extract neural states across the brain. We selected the data per brain area (further specified below) and applied Greedy State Boundary Search (GSBS; Geerligs et al., 2021). GSBS places boundaries in an iterative manner, and computes the overall fit for each possible number of states using a t-distance metric that represents the overall similarity within states and dissimilarity in consecutive states. Using this metric, we can extract the optimal number of states and do not need to define the number of neural states a priori. Specifically, we applied the state-GSBS algorithm which may place a full neural state at any given iteration (Geerligs et al., 2022), with *finetuning* set to 1 and *kmax* set to half the number of timepoints.

### Computing the match

To compute the alignment between stimulus features (i.e., exact timing of changes in narrator, changes in sound location, and event boundaries) and neural state boundaries, we first delayed the stimulus features by 4.5 seconds to correct for the haemodynamic delay (based on Oetringer et al., 2025a), and then by another 0.294 seconds, which was the average delay of story onset due to *Psychopy* having imprecise timings. We computed the match between stimulus features and neural state boundaries using a slightly adjusted version of Gaussian match previously used by Oetringer et al. (2025b). First, Gaussians with a forced maximum of 1 are projected on boundaries in the seed timeline (in this case, the delayed stimulus feature timelines). Next, per boundary in the stimulus feature timeline, the closest neural state boundary in the other timeline (in this case, neural state boundaries) is selected. The match value for that particular boundary in the stimulus feature timeline is determined by measuring the height of the Gaussian at the moment of the selected neural state boundary. The Gaussian match across the whole timeline is computed by taking the average match value across all boundaries in the seed timeline. Thus, the boundaries in the seed timeline are considered individually before averaging the values across boundaries to get one match value for the whole timeline.

Since the stimulus feature timeline has a much higher resolution than the neural state boundary timeline, the Gaussian needed to be downsampled. This was done by taking the maximum value of the Gaussian across the whole TR. Thus, if the exact timing of a stimulus feature boundary was at the end of a particular TR, then having a neural state boundary in that exact TR is considered a perfect match, while a neural state boundary that is one TR too late would give a lower match but still better than if the neural state boundary had been one TR too early. Although Gaussian match was originally developed with electrophysiological data in mind that has a high temporal resolution, we found that translating the metric to fMRI enabled us to take the precise timing of the stimulus features into account. This makes the metric more precise than for example Pearson’s correlation between time-series of neural state boundaries and stimulus boundaries.

The Gaussian match will depend on the chosen standard deviation (SD) of the Gaussian. The SD was set to either 1, 2, or 3 seconds, depending on the region of interest (further described below). The Gaussian match additionally depends on the number of boundaries in each timeline. More boundaries will lead to a higher Gaussian match, even when the timings of the boundaries are random. It is therefore important to compute the relative Gaussian match, which is the Gaussian match corrected for chance-level. This is done by shuffling the timings of the stimulus feature boundaries 1000 times, keeping durations between boundaries intact but in a different order, and computing the Gaussian match for each shuffle. The chance-level Gaussian match is then the average match across all shuffles. The relative Gaussian match is then computed from the raw Gaussian match (*match*_*raw*) and the chance-level match (*match*_*chance*) as (*match*_*raw−match*_*chance*)*/*(1*−match*_*chance*). Thus, a relative Gaussian match of 1 is perfect, and a relative Gaussian match of 0 is at chance-level.

### ROI definitions

We used the Schaefer atlas with 400 regions and 17 networks (Schaefer et al., 2018) to investigate any attention effect across the whole cortex. All regions were gray matter masked, and regions that were fully outside of the gray matter mask were excluded. Although all regions should have gray matter voxels, some regions may not be inside the mask due to lack of measurement in that region in one or more participants. This was the case for some regions in the orbitofrontal cortex, leaving us with 394 regions across the cortex, with an average size of 215 voxels (1720 *mm*^3^). To focus on regions that are relevant for a particular stimulus feature (changes in voice, changes in sound location, or event boundaries), we first extracted neural states from all regions and investigated the overall alignment with those stimulus features for various possible values of the Gaussian standard deviation (SD), regardless of attention condition. We did this by computing the Gaussian match between a particular stimulus feature and the neural state boundaries per region per attention condition, for three possible SD values: 1, 2, and 3 seconds. The Gaussian match was averaged across the three attention conditions. Per region and per SD, a p-value was computed using a one-tailed permutation test, with each permutation containing shuffled stimulus feature boundaries (keeping durations between boundaries intact). Per region, the lowest p-value across the three possible SDs was selected, and a region was considered a region of interest (ROI) for the main analysis when this selected p-value was below 0.05, without correction for multiple comparisons. The SD with the lowest p-value was then used in subsequent analyses with this ROI. This statistical test was intended to perform an initial selection of ROIs for our main attention analysis, therefore we used a lenient threshold without multiple comparison correction. We did not want to risk excluding ROIs that showed alignment in only one of the attention conditions. The selection of ROIs was performed per stimulus feature. Thus, we have a different set of ROIs (and SDs) for changes in voice, changes in sound location, and event boundaries.

### Attention analysis

We were particularly interested in the question of whether the alignment with a specific stimulus feature would improve when that feature is relevant for the task at hand, as compared to the feature being irrelevant. For changes in narrator, we therefore compared the narrator condition to the sound location and neutral condition together. More specifically, we computed the Gaussian match per selected ROI per condition (taking the three stories together). In this case, the Gaussian matches of the sound location condition and the neutral condition were taken together by taking the mean across these two conditions, giving us a Gaussian match for ‘other’. Then the values were converted to relative Gaussian matches by permuting the stimulus feature timelines 1000 times and correcting the Gaussian match for the average Gaussian match across permutations. The metric to be tested is then the relative Gaussian match in the narrator condition minus the relative Gaussian match of the other conditions. A null distribution was formed using the relative Gaussian matches of those same 1000 permutations, re-computing the differences between conditions. The one-tailed p-value was then computed on this null distribution of differences.

When investigating the effect of attention to sound location alignment, we instead compared the match in the sound location condition to the two other conditions together. Although event boundaries are never relevant for the attention task in particular, there is still a possibility that having an additional task on top of following the story could impact the alignment between neural state boundaries and event boundaries, either positively of negatively. We therefore did the same analysis for event boundaries, but then two-tailed and comparing the neutral condition to the other two attention conditions together. In all cases, FDR correction was applied for the number of ROIs per analysis to correct for multiple comparisons (Benjamini and Hochberg, 1995).

### Post hoc analysis for absence of attention effect

In the above mentioned attention analysis, we generally did not find the expected attention effect. Therefore, we further investigated whether such an attention effect is actually absent (rather than just not detected). To this end, we performed a post hoc Bayesian analysis to investigate whether there is any evidence for the absence of an attention effect. The main premise behind this analysis is that if there is an effect of attention on the timing of neural state boundaries, participants in the same attention condition should have more similarly timed boundaries than participants in different conditions. And if there is no effect of attention, we should see similar alignment across participants of different groups. To be able to investigate this, we first applied GSBS to the selected ROIs as before, but this time at the single-subject level, giving us subject-level neural state boundaries. The number of neural state boundaries was the same for all subjects, and was determined by applying GSBS at the group level, first averaging brain activity of all subjects together, taking all attention conditions together. Note that GSBS is generally unreliable at the single-subject level (Geerligs et al., 2021), but reliability is improved by determining the number of states at the group-level (similar to Lugtmeijer et al., 2025).

The next step was to check if we were indeed able to identify reliable neural state boundaries across participants on the single-subject level. To this end, we checked the within-condition alignment of neural states across participants. Note that each story had a different group of participants in each attention condition. We therefore only compared each participant’s neural state boundaries to those of other participants that had the same attention condition for the same story. More specifically, each participant’s alignment was computed by averaging the neural state boundary timelines of all other participants in the same attention condition during the same story, and then comparing this participant’s timeline to the average of others by computing Pearson’s r. This was done for the narrator condition in all ROIs that were selected for the narrator attention analysis, and for the sound location condition in all ROIs that were selected for the sound location attention analysis. For both of these conditions, we concatenated the results over stories, and then tested with a one-tailed Bayesian t-test (using the Python package *pingouin*) whether the between-subject alignment was above zero, separately for each selected ROI.

If there is a strong between-subject alignment of neural state boundaries within these attention groups, then we can conclude that the timing of the neural state boundaries is not random, and thus that we successfully extracted reproducible neural state boundaries at the single-subject level. This may not be the case for all ROIs. We therefore only selected the ROIs with strong evidence for alignment across participants within the same attention condition. Based on general practices (Huth et al., 2026; Kass and Raftery, 1995), log Bayes factors above 10 were considered strong evidence for this alternative hypothesis, above 3 as evidence for the alternative hypothesis, values below 1*/*3 as evidence for the null hypothesis, and below 1*/*10 as strong evidence for the null hypothesis. Log Bayes values between 3 and 1*/*3 were considered inconclusive.

Continuing with the ROIs that had strong evidence for within-group between-subject alignment, we investigated whether the alignment between the neural state boundaries of different participants depended on the attention condition they were in. If the amount of alignment does *not* change with a difference in attention task, we can conclude that attention does not affect the timing of neural state boundaries. We computed the between-condition alignment in a similar way as the within-condition alignment described above. We compared each participant’s neural state boundary timeline to the average of the neural state boundary timelines of participants that were in the other attention condition during the same story, using Pearson’s r. This was done for each condition separately. Then, we performed a within-subject two-tailed Bayesian t-test to test if the between-subject alignment was different between within-condition comparisons (computed above) and between-condition comparisons.

As an illustration, for the narrator condition we took the ROIs that were selected for this condition and tested which of these showed strong evidence for within-condition alignment between participants within this narrator condition. For these ROIs we tested whether the between-condition alignment was different when comparing participants in the narrator condition to participants in the sound location condition, and when comparing participants in the narrator condition to participants in the neutral condition. Thus, for each ROI that was selected for the narrator analysis, we investigate whether there is evidence for or against an attention effect. The analysis was similar for the sound location condition, investigating the ROIs selected for the sound location attention analysis, and comparing between-subject alignments with the narrator condition and the neutral condition separately.

## Results

### Behavioural tasks

The attention question for the narrator condition (i.e., “which narrator spoke more?”) was answered correctly in 94% of the cases, averaged across stories. For the sound location condition (i.e., “at which side was the story presented longer?”), this was 95%. As the chance-level performance was 50% in both cases, these results are indicative of the participants indeed having attended the relevant stimulus feature. Regardless of accuracy, participants also indicated the ratio by which one narrator or one side was presented more. The participants who answered the binary question correctly responded with 71% (SD = 6.48%) in the narrator condition and 72% (SD = 8.91%) in the sound location condition, averaged across participants and stories. This is slightly higher than the actual answers that ranged between 65 and 67%.

For the open-ended memory questions (Figure S2), the mean performance over participants was 40% (*SD* = 14%). Looking at each condition separately, the mean performances were 40% (*SD* = 19%) for the narrator condition, 39% (*SD* = 18%) for the sound location condition, and 0.41 (*SD* = 0.18) for the neutral condition. These results indicate that participants were generally able to follow the story despite having an extra attention task.

### ROI selection based on alignment

To investigate the effects of attention on the timing of neural state boundaries, we first selected a subset of ROIs in the Schaefer atlas which showed an alignment with each stimulus feature (changes in narrator, changes in voice, and event boundaries). The results are shown in Figure 1. In total, 60 regions showed an alignment between neural states and changes in narrator. These regions were somewhat spread across the cortex, including a cluster in the left early visual cortex, and a cluster around the right inferior frontal sulcus. This last region was previously found to have an auditory bias in working memory tasks (Noyce et al., 2022).

**Fig 1.**
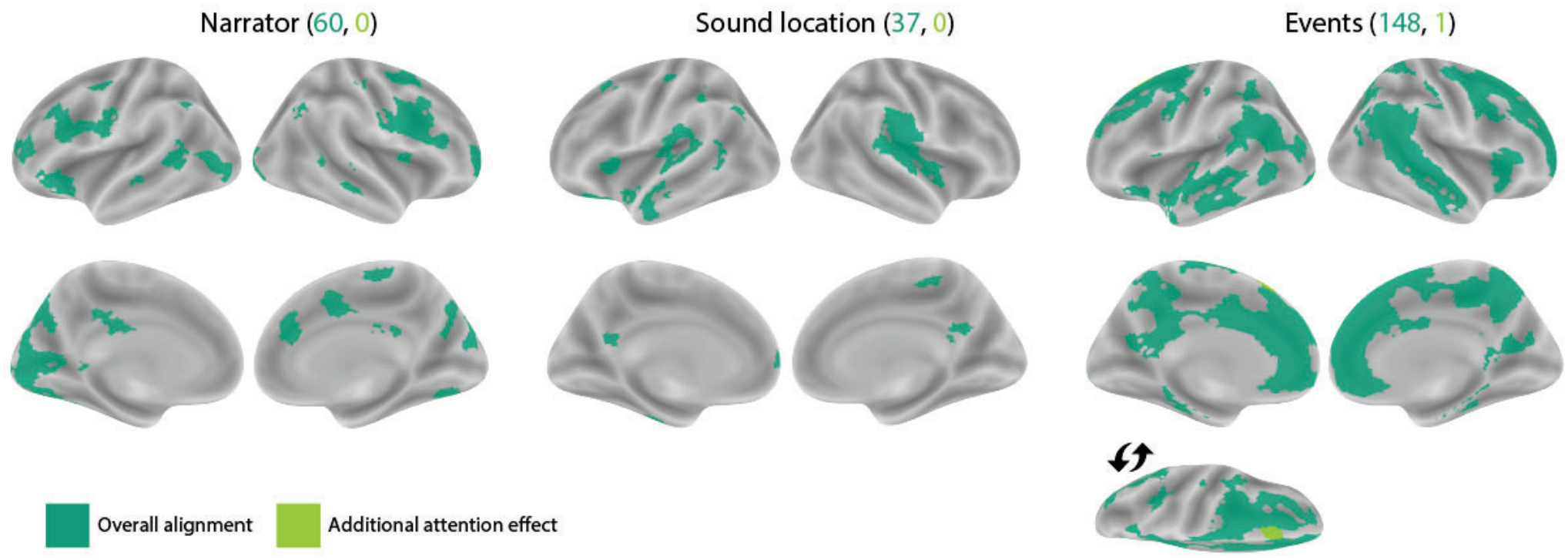
Alignment between neural state boundaries and stimulus features across the cortex. For each stimulus feature, the numbers in parentheses indicate the number of regions showing an overall alignment and the number of regions showing an attention effect on top of that overall alignment. All results are corrected for multiple comparisons.

The regions showing an alignment with sound location were more localized: a total of 37 regions showed such an alignment, with most at and around low-level auditory regions, in both the left and the right hemisphere.

Regions showing an alignment with events were numerous: a total of 148 regions showed this alignment, distributed across the cortex in a pattern that resembles the default mode network, similar to previous research (Geerligs et al., 2022; Oetringer et al., 2025a).

It is important to note that this analysis is not a proper test to identify regions with a significant alignment, as this analysis was used for ROI selection and intentionally made more lenient, to ensure we capture all regions that could have an attention effect. A proper statistical analysis to investigate which regions have a significant alignment with the stimulus features can be found in Supplementary Section F.

### Attention effect is generally not detected

To test the effect of attention on the timing of neural state boundaries, we investigated how the attention conditions modulated the alignment between neural state boundaries and the stimulus features (changes in narrator, changes in voice, and event boundaries). One region in the right angular gyrus showed improved alignment with narrator changes when attending the narrator, and three regions (one left orbitofrontal, and two in the right insula) showed an improved alignment with sound location changes when attending the sound location. However, none of these regions survived FDR correction for multiple comparisons. When comparing the alignment with event boundaries between the neutral condition and the other conditions, there was one region showing a difference after FDR correction: a region in the left superior frontal gyrus (Figure 1, right). In particular, the alignment with event boundaries was better when performing an attention task, as opposed to only following the story in the neutral condition. This is opposite to what we had expected, as attention to another aspect of the stimulus would be expected to reduce alignment with event boundaries.

To be sure that the rather complex measurement of Gaussian match was not the cause of the lack of attention effect, we re-did the analysis on the selected ROIs but replaced the Gaussian match by the simpler but less sensitive Pearson’s r. Computing the relative match with permutations was still included. For the narrator alignment and sound location alignment, this analysis again did not show an attention effect. For event alignment, there were now two ROIs showing an attention effect. Similar to the results in our analysis with the Gaussian match, both ROIs showed an increase in alignment with event boundaries when participants performed an attention task, rather than only following the story. Taken together, we conclude that the lack of attention effect is not due to the complexity of the Gaussian match metric.

In conclusion, we did not observe an effect of attention on the alignment with a relevant stimulus feature. This contradicts our hypothesis that neural state boundaries occur more often at moments that are relevant to the task at hand. Instead, we only found one region in which alignment with event boundaries improved when performing an attention task in addition to following the story.

### Post hoc: absence of attention effect

As we did not find the expected attention effect of improved alignment to the attended stimulus feature, we further investigated whether there was evidence for the absence of an attention effect on neural state boundaries. To do this, we first investigated whether the neural state boundaries at the subject-level were aligned between subjects performing the same attention task. If neural state boundaries show strong between-subject alignment within the attention group, this indicates that their timing is not random and that neural states are successfully extracted at the single-subject level. This was indeed the case in 30 ROIs out of 60 ROIs for the narrator condition (Figure 2A, left). For the sound location condition, 20 ROIs out of 37 showed strong evidence for between-group alignment (Figure 2A, right).

**Fig 2.**
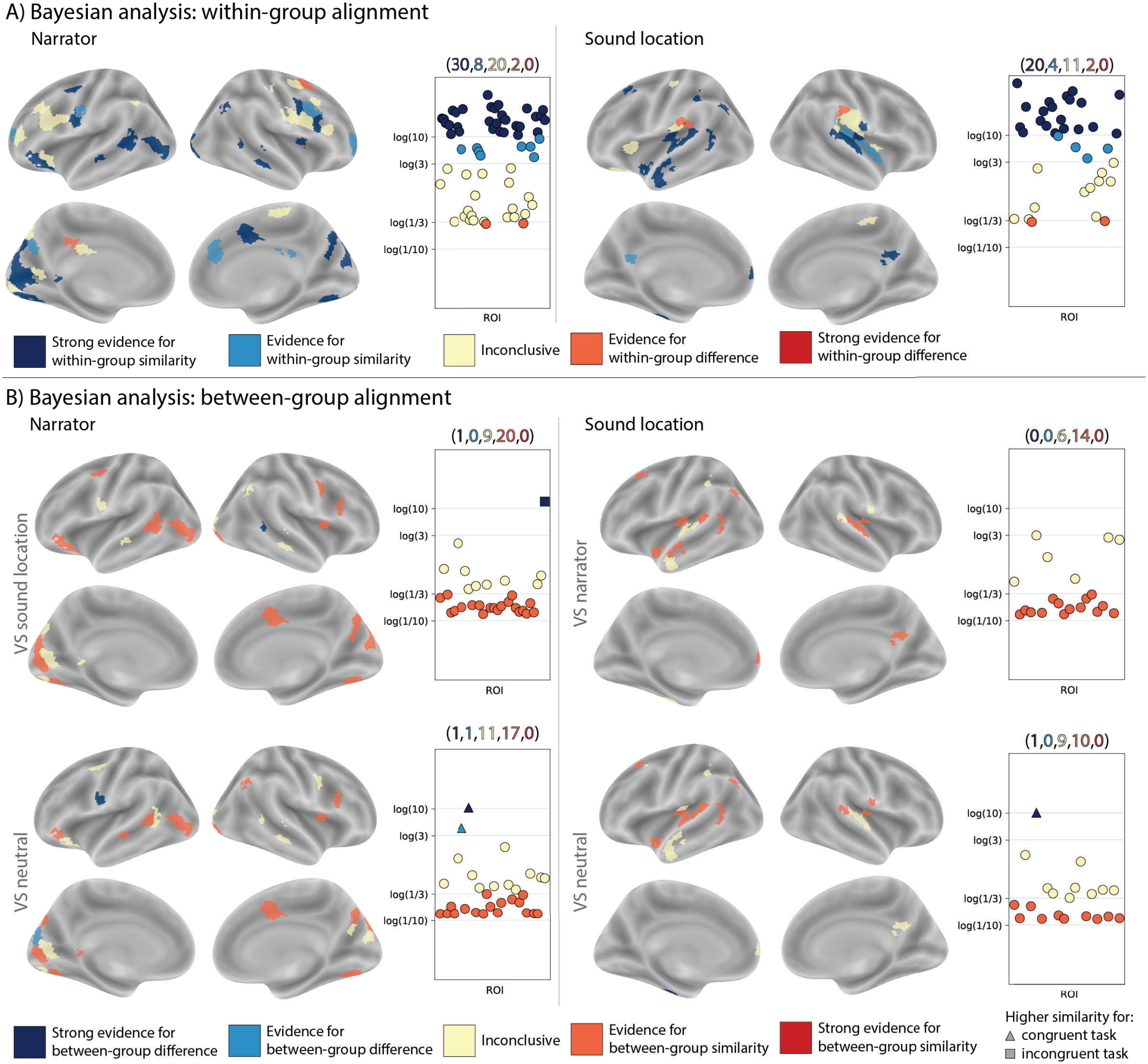
Post hoc Bayesian analysis, revealing that neural state boundary timing does not change with attention. A) A within-group comparison revealed that many ROIs have evidence or strong evidence for alignment between neural states of subjects in the same attention condition. The ROIs used here were those shown to have an alignment with the corresponding stimulus feature (Figure 1). B) A between-group comparison revealed that many ROIs have evidence for the neural state boundaries between subjects in different conditions being similar, indicative of a lack of attention effect. The ROIs used here were those shown to have strong evidence for within-group alignment in A. In both A and B, the coloured numbers above the scatter plots indicate the number of regions per Bayesian evidence category. Grey areas were not analysed. If there was (strong) evidence for a between-group difference, the scatter plot shows whether the alignment was then better within the congruent task (e.g., narrator condition in the narrator ROIs) or incongruent task (e.g., sound location condition in the narrator ROIs).

Continuing with the ROIs that have strong evidence for within-group between-subject alignment, we further investigated whether the alignment was different between participants in the same condition compared to participants in different conditions. Evidence that within-group and between-group alignment are equivalent in these ROIs would indicate that attention does not affect neural state boundary timing. When comparing the narrator ROIs of participants in the narrator condition to participants in the sound location condition (Figure 2B, left top), 20 out of 30 ROIs showed evidence for the absence of a difference. No ROIs had strong evidence for this effect, while 9 were inconclusive, and 1 had strong evidence for a difference in between-subject alignment depending on attention task. Comparing subjects in the narrator condition to subjects in the neutral condition (Figure 2B, left bottom) gives us 17 out of 30 ROIs with evidence for the absence of a difference. No ROIs had strong evidence for this effect, while 11 ROIs were inconclusive, and 1 ROI showed evidence for a difference between attention conditions, and another strong evidence for this same effect. Now comparing the sound location condition to the narrator condition 2B, right top), 14 out of 20 ROIs showed evidence for the alignment to be the same between the two groups. The remaining 6 ROIs were inconclusive. Thus, no ROIs showed any evidence for the presence of an attention effect. When comparing the sound location to the neutral condition (2B, right bottom), 10 out of 20 ROIs showed evidence for the alignment to be the same between the two groups. Another 9 ROIs were inconclusive, and the remaining 1 ROI has strong evidence for the presence of an attention effect.

Specifically looking at the four ROIs with (strong) evidence for the presence of an attention effect, 3 ROIs had better alignment between subjects when an attention task was performed (as opposed to the neutral condition, congruent with the task). For the remaining narrator-related ROI, between-subject alignment was actually better for subjects performing the (incongruent) sound location task as opposed to the (congruent) narrator task.

Taking everything together, most ROIs that survive the selection procedure show evidence for the absence of an attention effect. Many others are inconclusive, while only some do show a difference in neural state timing. We therefore conclude that, generally, there is no effect of attention on neural state boundary timing.

## Discussion

Although it has been hypothesized that event segmentation and neural states should depend on attention by improving the segmentation for the task at hand, our results did not provide support for this hypothesis. Specifically, we found that attending to a given low-level auditory feature did not increase alignment with that feature relative to conditions in which that same feature was task-irrelevant. In a post hoc analysis, we confirmed that the difference in attention condition generally does not impact the timing of neural state boundaries. These results challenge the assumption that attention straightforwardly enhances feature-specific segmentation and suggest a more nuanced relationship between attentional focus and event representation.

While across all ROIs, we found strong support for a lack of an attention effect, one ROI did show an increased alignment with event boundaries, specifically when they engaged in an additional attention task. Also in the post-hoc analysis, we found four ROIs that showed evidence for a difference in alignment between attention groups (with many more ROIs showing evidence for no difference). Three of these ROIs had a better alignment in the congruent condition, and one had better alignment in the incongruent condition. This indicates that, in these specific cases, a difference in attention task could affect the timing of neural state boundaries. Critically, these results do not suggest that segmentation is more in line with a stimulus feature when it is attended.

### The many facets of attention

In a naturalistic context, attention is related to many different processes that are often studied separately. Here, we explicitly instructed participants to attend one way or another. In a naturalistic context however, attention could also result from for example familiarity, experiences, emotion, and memory, all of which are used to interpret the current sensory input (Addleman and Jiang, 2019; Jiang, 2018). Previous studies have found that such aspects that indirectly relate to attention do affect event segmentation and neural states. For example, having expertise increases the alignment between identified event boundaries and important moments in a video of Olympic figure skating routines (Levine et al., 2017). This could be explained by novices looking at such movements in a relatively abstract way, while experts are more aware of the small details. In other words: the perceptual details they attend to are different. Familiarity also affects neural state boundaries. Lee et al. (2021) showed that having experienced the same stimulus before shifts neural state boundaries. Another study revealed that people from opposing political ideologies (liberal and conservative) watching the same political videos show a difference in neural states, particularly in line with moments of disagreements between the two ideologies (de Bruin et al., 2023). These studies show that memory, experience and motivation all effect event segmentation and neural states, potentially partly through modulations of attention.

Then the question comes up why we did not observe an effect of attention in our work. This might be due the nature of our stimulus and how it drives bottom-up attentional processes. Previous literature often divides attention up into bottom-up attention and top-down attention in both the visual domain (Egeth and Yantis, 1997; Katsuki and Constantinidis, 2014) and auditory domain (Kaya and Elhilali, 2017, but see also Awh et al. (2012)). The task that we gave to participants is an example of top-down attention: participants control whether they spend their attention on the changes in narrator or the changes in sound location (or neither). However, there is a possibility that the changes in narrator and sound location already affect attention in a bottom-up way. Similar to how the sudden sound of a ceramic plate that falls and breaks automatically grabs your attention, the changes in narrator and/or sound location may have already grabbed the attention of the participants. In support of this interpretation, we found that participants showed above change-level performance when we asked them which narrator or sound location occurred more frequently, even when they did not attention that feature. This dominance of a bottom-up attention effect, may have reduced the effect of our top-down attentional manipulation. The interaction between bottom-up and top-down attention could also be more complicated. Perhaps instructing participants to attend the narrator also leads to unintended extra attention to the sound location, as they are both low-level auditory features.

### Top-down attention could still play a role in different ways

In this study, we specifically investigated whether attending a particular low-level stimulus feature gave a better alignment with that particular feature when it is relevant rather than irrelevant. Although we did not find support for this hypothesis, top-down attention or the task at hand could still affect neural states in different ways. For example, De Soares et al. (2024) found a better alignment of neural state boundaries and location-relevant event boundaries when participants attended the location-related script rather than the social-related script in the same stimulus, particularly in the mPFC. Since these location-relevant boundaries were moments at which participants started attending a new location-related question, this supports the idea that a new task could lead to a neural state boundary in some regions such as the mPFC, similar to how switching tasks leads to behavioural changes in line with the presence of an event boundary (Wang and Egner, 2022). This is further supported by the same study, where supplementary analyses revealed that the attention effect disappeared when investigating target sentences (i.e., relevant moments for the question that participants had in mind) rather than the start of a new question to have in mind. Then, the effect of attention is not so much about what part of the stimulus is important, but rather about changing your current goal. This may be related to the finding that event boundaries often occur when a character in the movie (rather than the observer of the movie) has a change in goal (Levine et al., 2017; Zacks et al., 2009).

As our analyses focused on neural state boundary timing, another possibility is that top-down attention as investigated in this study may still influence the neural underpinnings of event segmentation in ways that go beyond state boundary timing. For example, we hypothesize that increased attention may lead to an increase of occurrence of a task-positive global brain state, characterized by strong activity in areas of the visual cortex and dorsal attention network (Gözükara et al., 2026b). This may especially be true at or around the moments of relevant changes in the external environment. A second possibility is that top-down attention affects the communication between regions across the cortex, perhaps visible in the alignment between these regions. A third possibility is that the interaction with the hippocampus is affected. Previous research has shown a hippocampal peak at the end of an event (Ben-Yakov and Henson, 2018; Gözükara et al., 2026a) or at the end of a neural state in the angular gyrus (Baldassano et al., 2017), which is often interpreted as memory encoding or information integration, or both (Cooper and Ritchey, 2020; Park et al., 2025). Perhaps this peak is decreased in amplitude when it concerns a moment that is irrelevant for one observer, as compared to another observer for whom that same moment is relevant, adjusting memory encoding and information integration to the current goal. Together, this shows that there are many different ways in which attention may be affecting the neural underpinnings of event segmentation, even if neural state boundary timing is not affected.

### Future directions

In the current study, we investigated one specific type of attention and one specific hypothesis on how attention could affect neural states and event segmentation. Although we did not find support for this hypothesis, a small difference in approach could illuminate further how attention actually affects neural states and event segmentation in a naturalistic environment, and how it does not.

One aspect to further investigate is the relevance of the attention task. Perhaps the stimulus features in our experimental design were too independent from the remaining of the stimulus to investigate attention in a natural environment. Participants were told to attend the narrator and the sound location, but these aspects were irrelevant to the interpretation of the stimulus itself. This would for example be different if the stimulus had been a conversation between two people, where a change in ‘narrator’ is actually meaningful. The independence in the current study allowed us to specifically study relevant versus irrelevant moments, avoiding any confound innate to the stimulus (Grall and Finn, 2022; Hamilton and Huth, 2020). Although the moments of the feature changes were chosen such that they could be relevant moments in the narrative (based on fine-grained event boundaries), the changes themselves were still not relevant to the narrative. Using a conversation as the stimulus would be interesting for future research, but careful considerations need to be made with the analysis and interpretations as for example a change in narrator would be likely to coincide with an event boundary.

Another possibility is to look more into a difference in attention that is the result of a difference in knowledge. Perhaps an ambiguous story can be presented with different contexts similar to Chen et al. (2026), such that different parts of the story are more relevant for one context than the other. Investigating differences in neural states between experts and novices would also be an interesting approach, which to our knowledge has only been done with behavioural event segmentation rather than neural states (e.g., Levine et al., 2017).

## Conclusion

Attention has been hypothesized to affect the way we segment information over time. Attention would adjust our segmentation to what is relevant, affecting underlying neural states. Here we specifically investigated whether attending a particular low-level stimulus feature would lead to improved alignment between that stimulus feature and neural states throughout the cortex. We found evidence for the absence of improved alignment, which challenges the assumption that attention straightforwardly enhances feature-specific segmentation. There can however still be many other ways in which attention drives neural states and event segmentation, such as when the attended feature contains higher level information or when they are more relevant in the narrative. A key factor to consider is that, in a naturalistic context, (uncontrolled) attention is heavily intertwined with other aspects that are often studied separately, including memory, expertise, emotion, values, and prediction.

## Data and code availability

All Python and Matlab code for data preprocessing and analysis, together with samples of the stimuli, can be found at github.com/dynac-lab/attention_and_neural_states. The behavioural data and (preprocessed) fMRI data can be found at Radboud Data Repository (DSC 2023.00033_833), and the full stimuli are available upon request. In future research, these data can be referred to as the *Narrattention* dataset.

## Author contributions

Djamari Oetringer (Conceptualization, Methodology, Software, Formal analysis, Investigation, Data Curation, Writing—original draft, Writing—review & editing, Visualization, Project administration), Dora Gözükara (Conceptualization, Methodology, Software, Writing—review & editing), Aya Ben-Yakov (Conceptualization, Methodology, Writing—review & editing) Karen Campbell (Conceptualization, Methodology, Writing—review & editing, Supervision), and Linda Geerligs (Conceptualization, Methodology, Writing—review & editing, Supervision, Project administration, Funding acquisition).

## Acknowledgments

We would like to thank Rosie Zheng for assisting in data gathering and promotion of both the behavioural event segmentation experiment and the fMRI sessions. We are additionally thanking Diede Booltink for her extensive help in gathering fMRI data and her keen eye to help detect technical problems early. Finally, we thank Umut Güçlü and Roel Willems for discussions and insights during the development of this study.

## References

Addleman, D. A. and Jiang, Y. V. (2019). Experience-driven auditory attention. Trends in Cognitive Sciences, 23(11):927–937.

Avants, B. B., Epstein, C. L., Grossman, M., and Gee, J. C. (2008). Symmetric diffeomorphic image registration with cross-correlation: evaluating automated labeling of elderly and neurodegenerative brain. Medical image analysis, 12(1):26–41.

Awh, E., Belopolsky, A. V., and Theeuwes, J. (2012). Top-down versus bottom-up attentional control: A failed theoretical dichotomy. Trends in Cognitive Sciences, 16(8):437–443.

Bailey, H. R., Kurby, C. A., Sargent, J. Q., and Zacks, J. M. (2017). Attentional focus affects how events are segmented and updated in narrative reading. Memory & Cognition, 45(6):940–955.

Baldassano, C., Chen, J., Zadbood, A., Pillow, J. W., Hasson, U., and Norman, K. A. (2017). Discovering event structure in continuous narrative perception and memory. Neuron, 95(3):709–721.e5.

Ben-Yakov, A. and Henson, R. N. (2018). The hippocampal film editor: Sensitivity and specificity to event boundaries in continuous experience. Journal of Neuroscience, 38(47):10057–10068.

Benjamini, Y. and Hochberg, Y. (1995). Controlling the false discovery rate: A practical and powerful approach to multiple testing. Journal of the Royal Statistical Society: Series B (Methodological), 57(1):289–300.

Chen, Y., Zada, Z., Nastase, S. A., Ashby, F. G., and Ghosh, S. S. (2026). Context modulates brain state dynamics and behavioral responses during narrative comprehension. Imaging Neuroscience, 4:IMAG.a.1116.

Clewett, D., DuBrow, S., and Davachi, L. (2019). Transcending time in the brain: How event memories are constructed from experience. Hippocampus, 29(3):162–183.

Cooper, R. A. and Ritchey, M. (2020). Progression from feature-specific brain activity to hippocampal binding during episodic encoding. Journal of Neuroscience, 40(8):1701–1709.

Cox, R. W. and Hyde, J. S. (1997). Software tools for analysis and visualization of fmri data. NMR in Biomedicine, 10(4-5):171–178.

Davis, E. E. and Campbell, K. L. (2023). Event boundaries structure the contents of long-term memory in younger and older adults. Memory, 31(1):47–60.

de Bruin, D., van Baar, J. M., Rodríguez, P. L., and FeldmanHall, O. (2023). Shared neural representations and temporal segmentation of political content predict ideological similarity. Science Advances, 9(5):eabq5920.

De Soares, A., Kim, T., Mugisho, F., Zhu, E., Lin, A., Zheng, C., and Baldassano, C. (2024). Top-down attention shifts behavioral and neural event boundaries in narratives with overlapping event scripts. Current Biology, 34(20):4729–4742.e5.

Egeth, H. E. and Yantis, S. (1997). Visual attention: Control, representation, and time course. Annual Review of Psychology, 48(1):269–297.

Esteban, O., Markiewicz, C. J., Blair, R. W., Moodie, C. A., Isik, A. I., Erramuzpe, A., Kent, J. D., Goncalves, M., DuPre, E., Snyder, M., et al. (2019). fMRIPrep: a robust preprocessing pipeline for functional MRI. Nature Methods, 16:111–116.

Esteban, O., Markiewicz, C. J., Burns, C., Goncalves, M., Jarecka, D., Ziegler, E., Berleant, S., Ellis, D. G., Pinsard, B., Madison, C., Waskom, M., Notter, M. P., Clark, D., Manhães-Savio, A., Clark, D., Jordan, K., Dayan, M., Halchenko, Y. O., Loney, F., et al. (2018a). Nipype (version 1.8.6). Software.

Esteban, O., Markiewicz, C. J., Goncalves, M., Provins, C., Kent, J. D., DuPre, E., Salo, T., Ciric, R., Pinsard, B., Blair, R. W., Poldrack, R. A., and Gorgolewski, K. J. (2018b). fMRIPrep (version 23.0.2). Software.

Geerligs, L., Gözükara, D., Oetringer, D., Campbell, K. L., van Gerven, M., and Güçlü, U. (2022). A partially nested cortical hierarchy of neural states underlies event segmentation in the human brain. eLife, 11:e77430.

Geerligs, L., van Gerven, M., and Güçlü, U. (2021). Detecting neural state transitions underlying event segmentation. NeuroImage, 236:118085.

Golumbic, E. M. Z., Ding, N., Bickel, S., Lakatos, P., Schevon, C. A., McKhann, G. M., Goodman, R. R., Emerson, R., Mehta, A. D., Simon, J. Z., et al. (2013). Mechanisms underlying selective neuronal tracking of attended speech at a “cocktail party”. Neuron, 77(5):980–991.

Gorgolewski, K., Burns, C. D., Madison, C., Clark, D., Halchenko, Y. O., Waskom, M. L., and Ghosh, S. S. (2011). Nipype: a flexible, lightweight and extensible neuroimaging data processing framework in Python. Frontiers in Neuroinformatics, 5:13.

Grall, C. and Finn, E. S. (2022). Leveraging the power of media to drive cognition: a media-informed approach to naturalistic neuroscience. Social Cognitive and Affective Neuroscience, 17(6):598–608.

Greve, D. N. and Fischl, B. (2009). Accurate and robust brain image alignment using boundary-based registration. NeuroImage, 48(1):63–72.

Guntupalli, J. S., Hanke, M., Halchenko, Y. O., Connolly, A. C., Ramadge, P. J., and Haxby, J. V. (2016). A Model of Representational Spaces in Human Cortex. Cerebral Cortex, 26(6):2919–2934.

Gözükara, D., Ahmad, N., Oetringer, D., and Geerligs, L. (2026a). Memory and hippocampal responses to event boundaries are modulated by global brain states. bioRxiv, pages 2026–04.

Gözükara, D., Oetringer, D., Ahmad, N., and Geerligs, L. (2026b). Multi-scale anti-correlated neural states dominate naturalistic whole-brain activity. eLife.

Hamilton, L. S. and Huth, A. G. (2020). The revolution will not be controlled: natural stimuli in speech neuroscience. Language, cognition and neuroscience, 35(5):573–582.

Hard, B. M., Recchia, G., and Tversky, B. (2011). The shape of action. Journal of experimental psychology: General, 140(4):586–604.

Haxby, J. V., Guntupalli, J. S., Nastase, S. A., and Feilong, M. (2020). Hyperalignment: Modeling shared information encoded in idiosyncratic cortical topographies. elife, 9:e56601.

Heusser, A. C., Ezzyat, Y., Shiff, I., and Davachi, L. (2018). Perceptual boundaries cause mnemonic trade-offs between local boundary processing and across-trial associative binding. Journal of Experimental Psychology: Learning, Memory, and Cognition, 44(7):1075–1090.

Huth, K. B., Haslbeck, J. M., Keetelaar, S., van Holst, R. J., and Marsman, M. (2026). Statistical evidence in psychological networks. Nature Human Behaviour, page 333–346.

Jenkinson, M., Bannister, P., Brady, M., and Smith, S. (2002). Improved optimization for the robust and accurate linear registration and motion correction of brain images. NeuroImage, 17(2):825–841.

Jiang, Y. V. (2018). Habitual versus goal-driven attention. Cortex, 102:107–120.

Kass, R. E. and Raftery, A. E. (1995). Bayes factors. Journal of the american statistical association, 90(430):773–795.

Katsuki, F. and Constantinidis, C. (2014). Bottom-up and top-down attention: different processes and overlapping neural systems. The Neuroscientist, 20(5):509–521.

Kaya, E. M. and Elhilali, M. (2017). Modelling auditory attention. Philosophical Transactions of the Royal Society B: Biological Sciences, 372(1714):20160101.

Ki, J. J., Kelly, S. P., and Parra, L. C. (2016). Attention strongly modulates reliability of neural responses to naturalistic narrative stimuli. Journal of Neuroscience, 36(10):3092–3101.

Kosie, J. E. and Baldwin, D. (2019a). Attention rapidly reorganizes to naturally occurring structure in a novel activity sequence. Cognition, 182:31–44.

Kosie, J. E. and Baldwin, D. (2019b). Attentional profiles linked to event segmentation are robust to missing information. Cognitive Research: Principles and Implications, 4(8).

Kurby, C. A. and Zacks, J. M. (2008). Segmentation in the perception and memory of events. Trends in Cognitive Sciences, 12(2):72–79.

Lahnakoski, J. M., Glerean, E., Jääskeläinen, I. P., Hyönä, J., Hari, R., Sams, M., and Nummenmaa, L. (2014). Synchronous brain activity across individuals underlies shared psychological perspectives. NeuroImage, 100:316–324.

Lee, C. S., Aly, M., and Baldassano, C. (2021). Anticipation of temporally structured events in the brain. Elife, 10:e64972.

Levine, D., Hirsh-Pasek, K., Pace, A., and Michnick Golinkoff, R. (2017). A goal bias in action: The boundaries adults perceive in events align with sites of actor intent. Journal of Experimental Psychology: Learning, Memory, and Cognition, 43(6):916–927.

Lugtmeijer, S., Oetringer, D., Geerligs, L., and Campbell, K. L. (2025). Temporal dedifferentiation of neural states with age during naturalistic viewing. Communications Biology, 8(1390).

Nastase, S. A., Connolly, A. C., Oosterhof, N. N., Halchenko, Y. O., Guntupalli, J. S., Di Oleggio Castello, M. V., Gors, J., Gobbini, M. I., and Haxby, J. V. (2017). Attention selectively reshapes the geometry of distributed semantic representation. Cerebral Cortex, 27(8):4277–4291.

Noyce, A. L., Lefco, R. W., Brissenden, J. A., Tobyne, S. M., Shinn-Cunningham, B. G., and Somers, D. C. (2022). Extended frontal networks for visual and auditory working memory. Cerebral Cortex, 32(4):855–869.

Oetringer, D., Gözükara, D., Güçlü, U., and Geerligs, L. (2025a). The neural basis of event segmentation: Stable features in the environment are reflected by neural states. Imaging Neuroscience, 3:imag_a_00432.

Oetringer, D., Henderson, S., Gözükara, D., and Geerligs, L. (2025b). Temporal propagation of neural state boundaries in naturalistic context. Cerebral Cortex, 35(10):bhaf284.

Park, J., Song, H., and Shim, W. M. (2025). Hippocampal systems for event encoding and sequencing during ongoing narrative comprehension. Communications Biology, 8:954.

Petkov, C. I., Kang, X., Alho, K., Bertrand, O., Yund, E. W., and Woods, D. L. (2004). Attentional modulation of human auditory cortex. Nature Neuroscience, 7:658–663.

Pradhan, R. and Kumar, D. (2022). Event segmentation and event boundary advantage: Role of attention and postencoding processing. Journal of Experimental Psychology: General, 151(7):1542–1555.

Pruim, R. H., Mennes, M., van Rooij, D., Llera, A., Buitelaar, J. K., and Beckmann, C. F. (2015). ICA-AROMA: A robust ICA-based strategy for removing motion artifacts from fMRI data. NeuroImage, 112:267–277.

Raccah, O., Doelling, K. B., Davachi, L., and Poeppel, D. (2023). Acoustic features drive event segmentation in speech. Journal of Experimental Psychology: Learning, Memory, and Cognition, 49(9):1494–1504.

Regev, M., Simony, E., Lee, K., Tan, K. M., Chen, J., and Hasson, U. (2019). Propagation of information along the cortical hierarchy as a function of attention while reading and listening to stories. Cerebral Cortex, 29(10):4017–4034.

Sava-Segal, C., Richards, C., Leung, M., and Finn, E. S. (2023). Individual differences in neural event segmentation of continuous experiences. Cerebral Cortex, 33(13):8164–8178.

Schaefer, A., Kong, R., Gordon, E. M., Laumann, T. O., Zuo, X. N., Holmes, A. J., Eickhoff, S. B., and Yeo, B. T. (2018). Local-global parcellation of the human cerebral cortex from intrinsic functional connectivity MRI. Cerebral cortex, 28(9):3095–3114.

Swallow, K. M., Barch, D. M., Head, D., Maley, C. J., Holder, D., and Zacks, J. M. (2011). Changes in events alter how people remember recent information. Journal of Cognitive Neuroscience, 23(5):1052–1064.

Swallow, K. M., Zacks, J. M., and Abrams, R. A. (2009). Event boundaries in perception affect memory encoding and updating. Journal of Experimental Psychology: General, 138(2):236–257.

Tustison, N. J., Avants, B. B., Cook, P. A., Zheng, Y., Egan, A., Yushkevich, P. A., and Gee, J. C. (2010). N4ITK: improved N3 bias correction. IEEE Transactions on Medical Imaging, 29(6):1310–1320.

Wang, Y. C. and Egner, T. (2022). Switching task sets creates event boundaries in memory. Cognition, 221(104992).

Williams, J. A., Margulis, E. H., Nastase, S. A., Chen, J., Hasson, U., Norman, K. A., and Baldassano, C. (2022). High-order areas and auditory cortex both represent the high-level event structure of music. Journal of Cognitive Neuroscience, 34(4):699–714.

Woodruff, P. W., Benson, R. R., Bandettini, P. A., Kwong, K. K., Howard, R. J., Talavage, T., Belliveau, J., and Rosen, B. R. (1996). Modulation of auditory and visual cortex by selective attention is modality-dependent. NeuroReport, 7(12):1909–1913.

Woods, D. L., Alho, K., and Algazi, A. (1992). Intermodal selective attention. i. effects on event-related potentials to lateralized auditory and visual stimuli. Electroencephalography and Clinical Neurophysiology, 82(5):341–355.

Yantis, S. (2008). The neural basis of selective attention: Cortical sources and targets of attentional modulation. Current Directions in Psychological Science, 17(2):86–90.

Zacks, J. M., Braver, T. S., Sheridan, M. A., Donaldson, D. I., Snyder, A. Z., Ollinger, J. M., Buckner, R. L., and Raichle, M. E. (2001a). Human brain activity time-locked to perceptual event boundaries. Nature Neuroscience, 4:651–655.

Zacks, J. M., Speer, N. K., and Reynolds, J. R. (2009). Segmentation in reading and film comprehension. Journal of Experimental Psychology: General, 138(2):307–327.

Zacks, J. M., Speer, N. K., Swallow, K. M., Braver, T. S., and Reynolds, J. R. (2007). Event perception: A mind-brain perspective. Psychological Bulletin, 133(2):273–293.

Zacks, J. M., Tversky, B., and Iyer, G. (2001b). Perceiving, remembering, and communicating structure in events. Journal of Experimental Psychology: General, 130(1):29–58.

