## Supplementary Materials for "Evaluating the Influence of Attention on Neural State Boundaries during Narratives"

### Supplementary Material

#### A Data inclusion

Of the 63 participants that were measured, five participants were excluded because of technical difficulties resulting in unusable measurements. Although ICA-AROMA was performed to remove motion artefacts, this preprocessing step does not fully guarantee that the preprocessed data is free from artefacts, especially if participants moved excessively. We therefore further investigated the data quality per participant per run by computing the inter-subject correlation (ISC) for each participant. This was done after ICA-AROMA correction but before hyperalignment. Specifically, we first computed the ISC across the whole brain using a searchlight method, comparing each participant’s average brain activity in a searchlight to the mean of each other participant’s average brain activity in the same searchlight during the same run (regardless of attention condition). The ISC of the whole brain was then determined by taking the mean across voxels. We also zoomed in on the left and right superior temporal gyrus (STG), a region that would be heavily involved when listening to stories. If any of these regions had an ISC of more than 2.0 standard deviations away from the mean, the participant’s motion parameters were additionally checked, and the run was excluded if indeed excessive motion resulted in low ISC even after ICA-AROMA. Two participants were fully excluded as they had excessive motion during the movie, making it impossible for their data to be properly hyperaligned. Another one was fully excluded for having excessive motion throughout the session.

This gave us a total of 55 included participants. Some specific runs of participants were however still excluded, giving a different number of participants per attention condition and story. In two cases, one specific run was removed because only that one run contained excessive motion. After each run with an audiobook story, participants subjectively indicated on a scale of 0 to 3 how well they could follow the story and how well they could keep the attention task in mind (if not in the neutral condition). Specific runs were then excluded when they responded with 0 or 1 on either of those questions (five runs across four participants). Another one run of one participant was excluded as they had reported to have fallen asleep. See table S1 for an overview of the final number of participants per narrative run and attention condition.

**Table S1.** Overview of the number of participants included in the analyses per narrative run. Each participant appears in each column and each row at most once; no participant was presented with the same story twice, and no participant was in the same attention condition twice.

| Attention condition | Story 1 | Story 2 | Story 3 | **Total** |
| --- | --- | --- | --- | --- |
| Narrator | 17 | 16 | 16 | **49** |
| Sound location | 19 | 14 | 19 | **52** |
| Neutral | 18 | 18 | 18 | **54** |
| **Total** | **54** | **48** | **53** | |

Of the final sample of 55 participants, 47 were also included in the functional localizer run described in Supplementary Section E. Five participants did not perform the full functional localizer task due to time constraints or technical difficulties. Two were further excluded due to excessive motion, and one was excluded as they reported they did not hear anything in the left ear during this task.

#### B Stimulus feature timing

Event boundaries, changes in narrator, and changes in sound location were all fully independent from each other. Per story, there were 14 to 16 event boundaries, 17 to 21 changes in narrator, and 16 to 22 changes in sound location. See Figure S1 for an overview of all the timings per story.

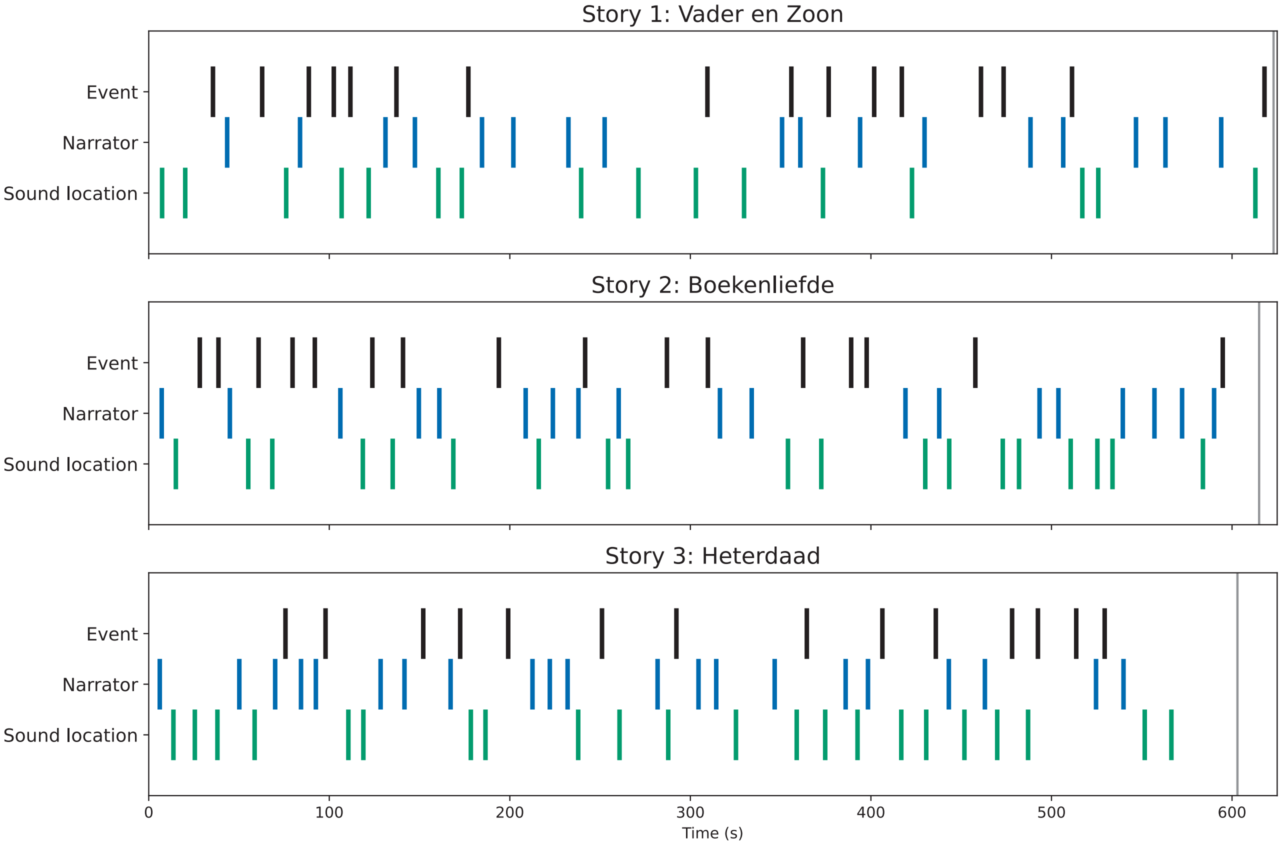


**Fig. S1.** Timings of event boundaries, changes in narrator, and changes in sound location for each story. The vertical gray lines indicate the end of the stimulus.

#### C Memory questions

Regardless of the attention condition, participants would also answer open memory questions after each story. Each story was followed by 16 questions with the same setup: an auditory cue was presented, which was one sentence from the story but with the original audio of the audiobook, thus without an edited voice pitch or sound location. Participants then had to answer the open question “which sentence came next?”, similar to Davis and Campbell (2023). Participants would press a button when they had thought of their answer. Then they kept their answer in mind for 10 seconds, to measure fMRI activity without motion artefacts. After these 10 seconds, participants would speak out their answer, while there voice was recorded with an MRI-compatible optical microphone with built-in noise suppression. The experimenter then pressed a button to continue to the next question. Participants were instructed that they did not have to report the exact sentence as it was presented in the story. Rather, their answer would be correct if it was clear to an observer that they had the right sentence in mind (i.e, when they reported the gist of the sentence).

Each set of 16 questions consisted of 4 question types with 4 questions per type: narrator, sound location, event, neutral. Questions of the narrator type had their cue end just before a change in narrator, and the answer to the question was right after the change in narrator. For the sound location type, the cue ended just before a change in sound location, and for the event type the cue ended just before an event boundary. For the neutral type, the cue ended at a moment with no change in narrator or sound location, and not at an event boundary.

The voice recordings of the participants were first converted to text using the Python package *whisper*, followed by a manual check and adjustments when *whisper* was incorrect. Two independent raters, blind to the attention condition and question type, labelled each response as either correct or incorrect, textually comparing the response of the participants to the actual sentence. When the two raters had given a different label ($3.5\%$ of the cases), they would discuss the discrepancy to either conclude correct or incorrect together. As this task was generally considered to be difficult, the same two raters also labelled each response as correct or incorrect when comparing the response to the second sentence after the cue, rather than the first sentence.

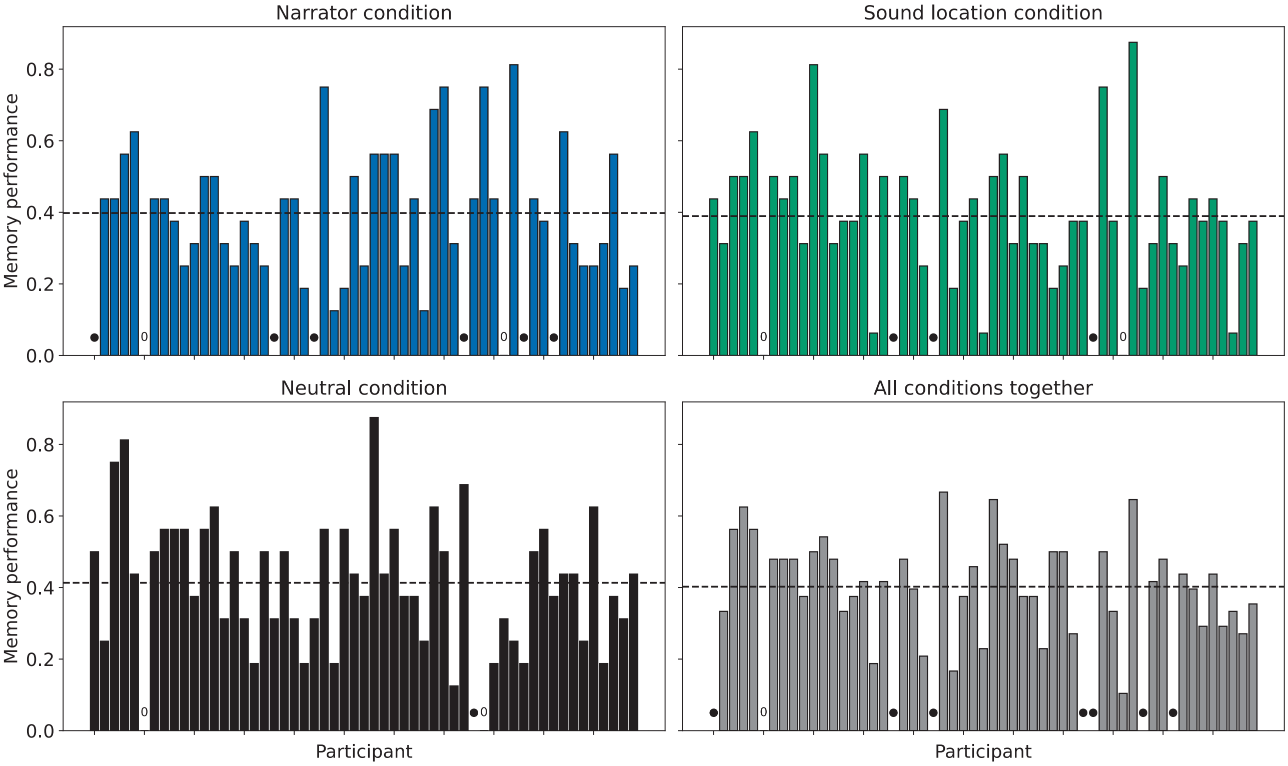


**Fig. S2.** Memory performance per participant, per condition and all conditions together, counting both the first sentence and the second sentence after the cue as correct. The ‘0’ indicates a participant with zero correct responses. The black dots indicate that that particular participant was excluded for that run. When plotting all conditions together (right-bottom), participants were excluded if they were excluded for one or more conditions.

#### D Online pilot to test attention task

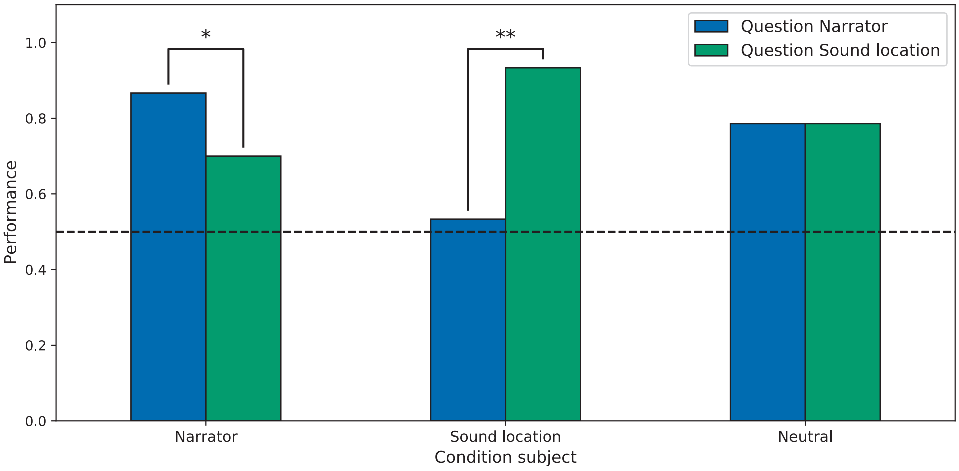


**Fig. S3.** Performance on each attention question for each attention condition in an online behavioural pilot.

The attention task and memory questions were rigorously piloted through (online) pilots. The final attention task and stimuli, including the exact timings of changes in narrator and sound location, were tested in an online behavioural study with an independent group of participants (N=90 before exclusion, 50 male, 40 female, mean age 30.3). All participants were native speakers of Dutch. Three participants were excluded as they failed the sound check at the start, two were excluded as they responded with the default value of 51 to the percentage question, and another six were excluded for indicating that they were ‘very distracted’ when asked about how well they could focus in their environment. This gave us a final group of participants of 79.

Unlike the final fMRI design, participants were only presented with one story and one attention condition (including neutral). This made it possible to test the performance on the irrelevant attention question(s): all participants, regardless of attention condition, were asked which narrator spoke more and on which side the stimulus was presented longer. These questions were followed by the percentage question and memory questions, similar to the fMRI design.

The performance per story within the same attention condition were concatenated. A within-subject one-tailed t-test revealed that subjects in the narrator condition performed better on the narrator question than the sound location question (Figure S3, $p = 0.028$) and subjects in the sound location condition also performed better on the sound location question ($p = 0.001$). In the neutral condition, there was no difference between performance on the narrator question and performance on the sound location question. Taken together, these results show that answering the attention question really requires having attended the relevant stimulus feature, and thus that the attention task as used in the fMRI experiment is an appropriate task to control attention.

#### E Functional Localizer

At the end of the fMRI session, participants also participated in a functional localizer task meant to enable us to find low-level ROIs that are particularly sensitive to changes in narrator and sound location. These ROIs were in the end not used in our main analysis, but are nonetheless made available together with the data.

The functional localizer task consisted of 16 blocks with 5 sentences per block, and a 12-second break between blocks, which ended with a 3-second countdown to the start of the next block. The sentences were independent from each other, taken from other stories from the same audiobook as the main stories, and presented without further context. Each block was presented with one set of adjustments: either the high-pitch narrator or the low-pitch narrator, together with either the left-dominant or right-dominant sound location, giving four possible combinations. In each set of 4 blocks, the same sentences were repeated but with a different combination of adjustments per block. To ensure that the participants kept attending the sentences, they were given the task to press a button whenever they heard an immediate repetition of the last word of a sentence. This happened a total of 8 times, with a maximum of one time per block. For some participants, the functional localizer paradigm was skipped due to time constraints.

#### F General alignment analysis

In our main analysis, we first investigated which regions across the cortex showed an overall alignment with stimulus features regardless of attention condition. These regions were then used for further analysis. We were intentionally lenient to prevent us from missing regions that have a significant alignment in one attention condition but not in the other, which would still be a proper attention effect. In particular, multiple comparison correction across the 400 regions was not applied, and a p-value was computed three times per region (once per Gaussian SD). The region was selected as an ROI in further analyses if at least one p-value was below 0.05, without correction for multiple comparisons.

To actually investigate which regions show a significant alignment with particular stimulus features, we slightly adjusted the ROI-selection analysis: one p-value was computed for 3 Gaussian SDs together, by taking the max relative Gaussian match across the three SDs, for both the actual data and for each permutation. Then, FDR correction was applied across the 400 regions. Before FDR correction, 30 regions spread across the cortex showed an alignment between neural state boundaries and changes in narrator, including visual areas and right inferior frontal sulcus (Figure S4, left), but none of these regions survived the correction. Three regions centred in the right insula had a significant alignment with changes in sound location after correction (Figure S4, middle). For the event boundaries, 10 regions had a significant alignment after correction, spread across the cortex, including right angular gyrus and bilateral precuneus (Figure S4, right).

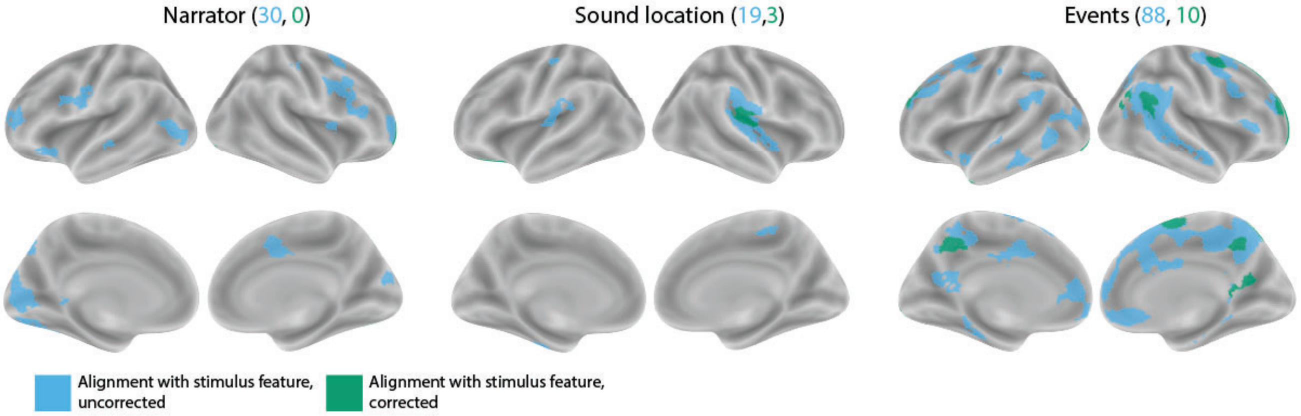


**Fig. S4.** Alignment between neural state boundaries and stimulus features across the cortex, before and after correction for multiple comparisons. For each stimulus feature, the numbers in parentheses indicate the number of regions with a significant alignment before and after correction.
